# Metabolomic progression towards heat death depends on intensity and duration of thermal exposure

**DOI:** 10.64898/2026.12.11.773193

**Authors:** Jonas Bruhn Wesseltoft, Herve Colinet, Nathalie Le Bris, Andreas Havbro Faber, Johannes Overgaard, Michael Ørsted

## Abstract

Ectotherms accumulate thermal damage at stressful temperatures in an exponential and highly predictable manner as described by The Thermal Death Time (TDT) model. This allows calculating the exact ‘dose’ of thermal damage that results in heat death even at fluctuating temperatures. However, it remains unexplored whether the accumulation of heat damage is characterized by the same metabolic response across the range of mildly stressful to highly stressful temperatures. To investigate this, we exposed *Drosophila suzukii* to the same time-dependent ‘doses’ of thermal damage at three stressful temperatures: 35, 37 and 39°C. Targeted metabolomic analysis revealed a marked difference between metabolic responses at high (37 and 39°C) versus moderate (35°C) stressful temperatures. A time-dependent response was observed across treatments in which free amino acid concentrations spiked early, especially in the shorter treatments (Lt_50_ at 39°C < 20min). This was accompanied by characteristic metabolic signatures suggesting a disruption of mitochondrial function and increase in anaerobic metabolism which increased in severity over time, particularly in the longer treatments (Lt_50_ at 35 °C ≈ 4.5h). Our results suggest that although the TDT model can reliably predict physiological accumulation of heat stress, this is not representative of identical metabolomic changes in the organism, which appears to be more strongly driven by the duration of stress exposure. Further study of these dynamics will be critical for understanding the additive nature of thermal stress across temperatures and the physiological implications thereof.

## Introduction

Many species, including insects, will face exposure to increasingly stressful temperatures as a result of anthropogenic climatic changes (Holzmann et al., 2026; Wesseltoft et al., 2026). As temperature is among the most important environmental determinants of survival, fitness and distribution in insects, it is crucial to understand the complex physiological responses to thermal stress. While important work has identified thermal limits in insects, most of these studies have traditionally focused on single-metric thermal limits such as the critical thermal maximum (CT_max_; Kellermann, Loeschcke, et al., 2012; Kellermann, Overgaard, et al., 2012; Overgaard et al., 2014; Sunday et al., 2012; van Heerwaarden & Sgrò, 2021). Such measures can provide knowledge about the thermal biology of ectotherm organisms and their environmental limits but tend to ignore the important aspect of exposure duration of thermal stress, and thus risk overestimating the true thermal tolerance limits (Arnold et al., 2025; Jørgensen et al., 2019, 2021; Ørsted et al., 2022; Rezende et al., 2014). The re-introduced thermal death time (TDT) model describes the predictable relationship between temperature and exposure duration and thus provides a more granular understanding of the effects of stressful temperatures in ectotherms. It yields crucial information about the accumulation of thermal stress at temperatures below the critical limits obtained by e.g. CT_max_ (Ørsted et al., 2024, 2026; Rezende et al., 2014).

An important feature of the TDT model is the distinction between the zone of permissive temperatures, where normal biological functions are sustained as described by classic thermal performance curves (TPCs) (Colinet et al., 2015; Sinclair et al., 2016), from the zone of stressful temperatures, in which TDT describes the exponential decrease in survival times with increasing temperature(Faber, Møller, et al., 2026; Fry et al., 1946; Jørgensen et al., 2019, 2021; Ørsted et al., 2022; Rezende et al., 2014). This time-temperature relationship describes a finite ‘dose’ of thermal injury that an individual can sustain before succumbing to heat failure, which can be obtained at any single or multiple combined stressful temperatures. This relationship seems to be conserved across ectothermic animals and plants (Faber et al., 2024; Jørgensen et al., 2021, 2022), and makes it possible to more accurately determine whether a species can survive and thrive in a given location than the simpler single measure limits. The two temperature ranges are separated by the critical temperature (T_c_) limit above which thermal injury accumulates faster than the organisms can recover via homeostatic repair capacity (Faber et al., 2024; Ørsted et al., 2022; Rezende et al., 2014). With proper parameterization of the thermal dependency of injury accumulation and repair, it is possible to determine the total amount of thermal damage that is accumulated and repaired across a period of varying temperatures. Importantly, the accumulated damage can exceed the survivable dose of heat stress even though temperatures never reach the absolute thermal limits such as CT_max_ of the species (Arnold et al., 2025; Ørsted et al., 2026). This is even more pronounced for sublethal traits like fecundity and fertility, which are negatively affected at significantly lower temperatures than those necessary for a lethal dose and thus potentially a more limiting factors for the distribution of insects (Colinet et al., 2025; Ørsted et al., 2024; Schow-Madsen et al., 2025; van Heerwaarden & Sgrò, 2021). Studying the dose dependent nature of thermal tolerance will thus provide more realistic estimates of survival and distribution in natural environments.

There is no consensus on a single physiological mechanism causing heat mortality. It is more likely a combination of dysfunctions operating in unison, including protein denaturation, membrane instability, insufficient oxygen supply, thermal inactivation of enzymes or other unbalanced thermal effects on metabolic reactions (Feder & Hofmann, 1999; Hasanuzzaman et al., 2013; Jutfelt et al., 2018; Vornanen, 2020). In the TDT framework, it has previously been proposed that the same combination of mechanisms is responsible for heat failure at both intense and moderately stressful temperatures above T_c_, but that the rate of these disruptive mechanisms progresses much faster at higher temperatures (Bowler & Kashmeery, 1979; Faber, Borgen, et al., 2026; Jørgensen et al., 2022; Ørsted et al., 2022). This is supported by the lack of a break point in the thermal sensitivity of heat failure (the log-linear TDT curve) and the fact that heat injury at different stressful temperatures has been shown to accumulate additively across taxa (Faber et al., 2024; Faber, Møller, et al., 2026; Fry et al., 1946; Jørgensen et al., 2021; Ørsted et al., 2026). These assumptions rely mostly on ultimate endpoints such as heat coma or death, as the underlying degree of thermal injury is hard to observe or quantify. Thus, the molecular mechanisms underlying dose-dependent heat stress remain poorly understood. For this purpose, metabolomics, the profiling of small-molecule metabolites offers a sensitive window into the biochemical state of an organism under stress (Bundy et al., 2009; Hayward & Colinet, 2023). While most studies of metabolomic effects on thermal stress in ectotherms have been performed using cold tolerance (Colinet et al., 2012; Mensch et al., 2021; Olsson et al., 2016; Williams et al., 2014), several studies have characterized the metabolomic response of insects to heat stress (Li et al., 2025; Malmendal et al., 2006; Noer et al., 2022), revealing consistent patterns of amino acid accumulation and disruption of energy metabolism. However, the vast majority of these studies have used only one or a few combinations of temperature and duration of stress exposures, making it impossible to disentangle the effects of temperature from those of cumulative stress dose or exposure duration. This limits the mechanistic inferences about whether thermal damage at different temperatures is driven by the same or distinct molecular processes, a question with important implications for understanding stress physiology across thermal regimes and for modeling species’ responses to realistic, complex heat exposure profiles.

To study the simultaneous effect of temperature and exposure duration on the ectotherm metabolomic profile, we exposed the invasive agricultural pest *Drosophila suzukii* to varying doses of thermal stress (0-100% of the predicted median survival duration, Lt_50_) at a set of 3 stressful temperatures ranging from moderately stressful (35°C, Lt_50_ ∼ 266min) through highly stressful (37°C, Lt_50_ ∼ 57min) to acutely lethal (39°C, Lt_50_ ∼ 17min). This allowed us to investigate the metabolomic profile of identical doses of stress at different exposure temperatures and thus elucidate whether the same molecular mechanisms are involved in the progression from healthy to acutely stressed individuals at different stress intensities. Based on the predictive and additive nature of the thermal damage accumulation in the TDT model, we hypothesized that identical thermal injury doses at different stressful temperatures would manifest through similar, if not identical metabolomic profiles and progressions.

## Methods

### Fly husbandry

The population of *D. suzukii* used in this study originates from a population in Thorigné-Fouillard, France, originally field collected in October 2020. Flies were maintained at 23°C and 50% RH at a 12:12 h light/dark cycle, and reared on standard Leeds medium composed of dry yeast (60 g L^−1^), sucrose (40 g L^−1^), oatmeal (30 g L^−1^), agar (16 g L^−1^), Nipagen (12 mL L^−1^) and acetic acid (1.2 mL L^−1^). Each generation was homogenized across individual bottles to avoid inbreeding and produce a larger gene pool.

For experiments, newly eclosed flies were anesthetized using CO_2_ for no more than 5 minutes, during which they were sexed and females discarded in order to limit the signal noise from the reproductive system of female flies in the subsequent metabolomic analysis. Collected males were returned to vials containing standard Leeds medium until used. This process was repeated for 5 days, after which all flies were left for 2 additional days to ensure recovery from CO_2_ anesthesia. Thus, tested flies were between 2 and 7 days old. All flies were mixed prior to testing to prevent an age-dependent signal.

### Dose dependent heat stress

To investigate the metabolic profile of heat injury across a range of stressful temperatures, flies were exposed at 35, 37 and 39°C for durations corresponding to 0, 25, 50, 75 and 100% of the temperature-specific Lt_50_ estimates reported in (Ørsted et al., 2024). For 39°C, Lt_50_ was calculated using the linear model presented, and confirmed with a pilot study (data not shown). For each dose and temperature, 7 replicates of 10 males (metabolomics) and 1 separate pool of 12-15 flies (for confirming TDT dose fractions) were individually moved to 15 mL glass vials with a droplet of standard Leeds medium in the lid to prevent desiccation and vials were then submerged in a preheated water bath at the designated temperature. For each temperature treatment, an additional 19 male flies were included in the water bath and observed until cessation of movement to determine the time of coma onset. This was done to further validate compliance with previous findings (Supplemental 1). Note that doses are calculated relative to survival, not coma times. Additionally, 7 replicates of 10 flies were moved to individual 15 mL glass vials and kept on the benchtop at room temperature as unexposed controls for the duration of the exposure treatments. Treated flies for metabolomics were removed from the water bath at the designated times, creating 7 pools of 10 flies in safe lock Eppendorf tubes which were immediately flash frozen in liquid nitrogen before being moved to a −80°C freezer. Simultaneously, all flies from the TDT vials were transferred to a 17 mL tube with standard Leeds media and left at 23°C, storing the tube on its side. After 48 hours, the survival was recorded. Subsequently, each pool of flies was weighed on a microscale (Sartorius Quintix35) before quickly being returned to −80 °C.

**Table 1:** Exposure durations for each treatment (hh:mm:ss) based on model from (Ørsted et al., 2024). Each treatment consisted of 7 replicates of 10 age-randomized male *D. suzukii* flies. 100% dose treatment is equivalent to Lt_50_.

|  | 35˚C | 37˚C | 39˚C |
|---|---|---|---|
| 0% | 00:00:00 | 00:00:00 | 00:00:00 |
| 25% | 01:06:35 | 00:14:10 | 00:04:09 |
| 50% | 02:13:09 | 00:28:21 | 00:08:18 |
| 75% | 03:19:43 | 00:42:31 | 00:12:28 |
| 100% | 04:26:18 | 00:56:42 | 00:16:37 |

### Gas Chromatography Mass Spectrometry (GCMS) - Metabolomic profiling

Metabolites were extracted from pools of flies by adding 2 tungsten beads and 750 µL cold methanol/chloroform (2:1) solution to each tube which were then bead-beaten for 1.5 min at 20 agitations per second before being returned to freezer for at least 30 min. 500 µL cold ultra-pure water was added before vortexing and centrifuging for 5 min at 4000g and 4 °C. 800 µL of the upper phase was pipetted off and kept, while lower phase was discarded. 150 µL extract was moved to a glass vial with 20 µL internal standard (ISTD) (1:1 D_glycose-d7 & glycine d5) and vacuum dried.

Derivatization was performed by adding 30 µL methoxypyridine (25 mg mL^−1^ methoxyamine hydrochloride (CAS-no. 593-56-6) in pyridine (CAS-no. 110-86-1)) to glass vial and heating the solution to 40 °C for 1 hour, agitating with a hula mixer. This was subsequently repeated with 30 µL N,O-bis (triméthylsilyl) trifluoroacétamide (BSTFA, CAS-no. 25561-30-2).

An Agilent 7890B gas chromatograph coupled to a 5977B mass spectrometer was used for the separation and detection of the metabolites. For each sample, 1 μL was injected (Injector temperature: 250°C; split mode with a split ratio of 25:1); the temperature of the oven increased from 60 to 325°C at a rate of 10°C/min, and then remained at 325°C for 10 min. We used a 30-m fused silica column (HP5-ms Ultra Inert 30 m, I.D. 0.25 mm, thickness 0.25 μm, 5% phenyl-methylpolysiloxane, Agilent Technologies), and the gas carrier (Helium) had a flow of 1 mL per min. The temperatures of the transfer line and ion source were 280 and 230°C, respectively. Metabolite fragmentation and ionization were carried out by electronic impact (electron energy: 70 eV) and detected with the single ion monitoring (SIM) mode. The detected peaks were identified and annotated with MassHunter B 09.00 / Build 9.0.647.0 Agilent workstation software. The detection of specific major ions for 64 compounds (3 ions per compound: 1 quantifier ion and 2 qualifier ions at a specific retention time) was performed. Calibration curves were established prior to each analysis using pure metabolites, and a quality control standard was added every 20 samples.

A Monte-Carlo randomization test revealed no significant differences between the two control groups (p = 0.0543). However, due to the low p-value, the different batches will be considered as part of the data analysis (Appendix 1).

By comparing score distance with the orthogonal distance for all samples in each temperature treatment, we find that two values in each group are extreme, while no outliers were observed across the dataset (Appendix 2).

### Statistical analysis

All statistical analyses were performed in R version 4.4.0. Dose-response curves for survival (Lt50) and coma (Et50) were fitted using Weibull-1 models. Thermal sensitivity coefficients (z-values) were calculated from the slopes of log-linear regressions of Lt50 and Et50 against temperature.

Metabolite concentrations were analyzed using ANOVA2 with dose and temperature as fixed factors, and their interaction, to identify metabolites significantly affected by stress dose, temperature treatment, or both. Metabolite concentrations were normalized to sample dry mass prior to analysis. Principal component analysis (PCA) was performed on all metabolomic samples to visualize patterns of metabolite variation across treatments. The first two principal components (PC1 and PC2) were retained for interpretation. Separate PCA models were constructed within each temperature treatment to compare loadings between temperature conditions. For each of these PCA models, the loadings were ranked according to their position along PC1, indicating to what degree each metabolite drives the primary spread in the analysis, which was followed by a pairwise comparison of these ranks for all temperatures. This allowed us to better disentangle the effects of dose and temperature in that a similar ranking of specific metabolites for different temperatures would suggest that the mechanism of metabolic changes as a response to heat stress are conserved between the given temperatures. Conversely, if there was not a congruence between the ranks of metabolites it would suggest that a different pathway or mechanism was responsible for any observed metabolomic shifts in response to heat damage.

Monte-Carlo randomization tests (10,000 permutations) were used to assess whether treatment groups differed significantly in multivariate metabolomic space. Statistical significance was set at α = 0.05 throughout.

## Results

### Time to death and coma decrease exponentially with temperature

Dose-response curves for survival and coma exhibited similar negative trends between all three tested temperatures, with increasingly shorter tolerable durations with increasing temperatures. Additionally, coma onset preceded mortality at all exposure temperatures and showed greater thermal sensitivity than mortality, as reflected in steeper slopes of the log-linear regressions (Figure 1A-C). The estimated Lt_50_ (for mortality) and Et_50_ values (for coma times) both revealed an exponential decrease with increasing temperatures with high coefficients of determination (R^2^ > 0.96; Figure 1D & Appendix 3).

**Figure 1.**
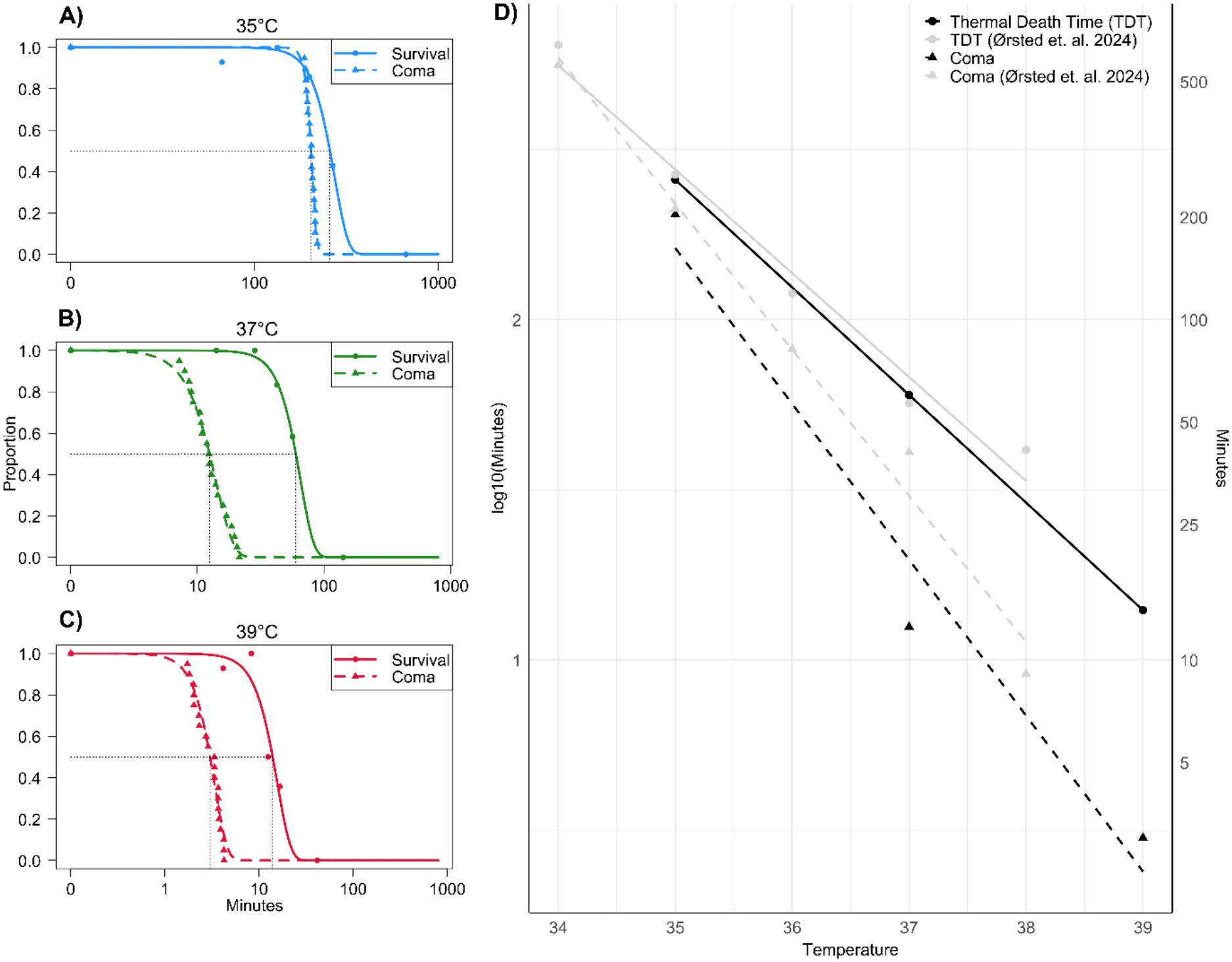
Dose-response curves for A) 35, B) 37 and C) 39°C treatment for both 48h survival (Lethal time, Lt_50_) and coma (effective time, Et_50_). Triangles represent the time of coma for each individual while dots represent the proportion of individuals alive 48h after treatment. Fitted Weibull-1 dose-response models with a maximum upper limit of 1 represent coma (dashed lines) and survival (solid lines). D) Log-linear regressions of Et_50_ (for coma; black dashed line) and Lt_50_ values (Thermal Death Time (TDT) for mortality; black solid line) obtained from dose-response models (A-C). Second y-axis shows actual exposure durations. For reference, TDT curves for survival and coma from Ørsted et. al. (2024) is shown in grey solid and dashed lines, respectively.

### Different dose-response trends between functional groups

Of the investigated panel of 64 metabolites, quantifiable results within the calibration range were obtained for 38 metabolites (Supplemental 2). These consisted of 14 amino acids, 7 sugars, 8 metabolomic intermediaries, 6 polyols, 2 neurotransmitters and 1 other metabolite (Figure 2). Notably, there were considerably different metabolomic effects of temperature, particularly between 35°C and the other two temperatures, in which a different trends were observed.

**Figure 2.**
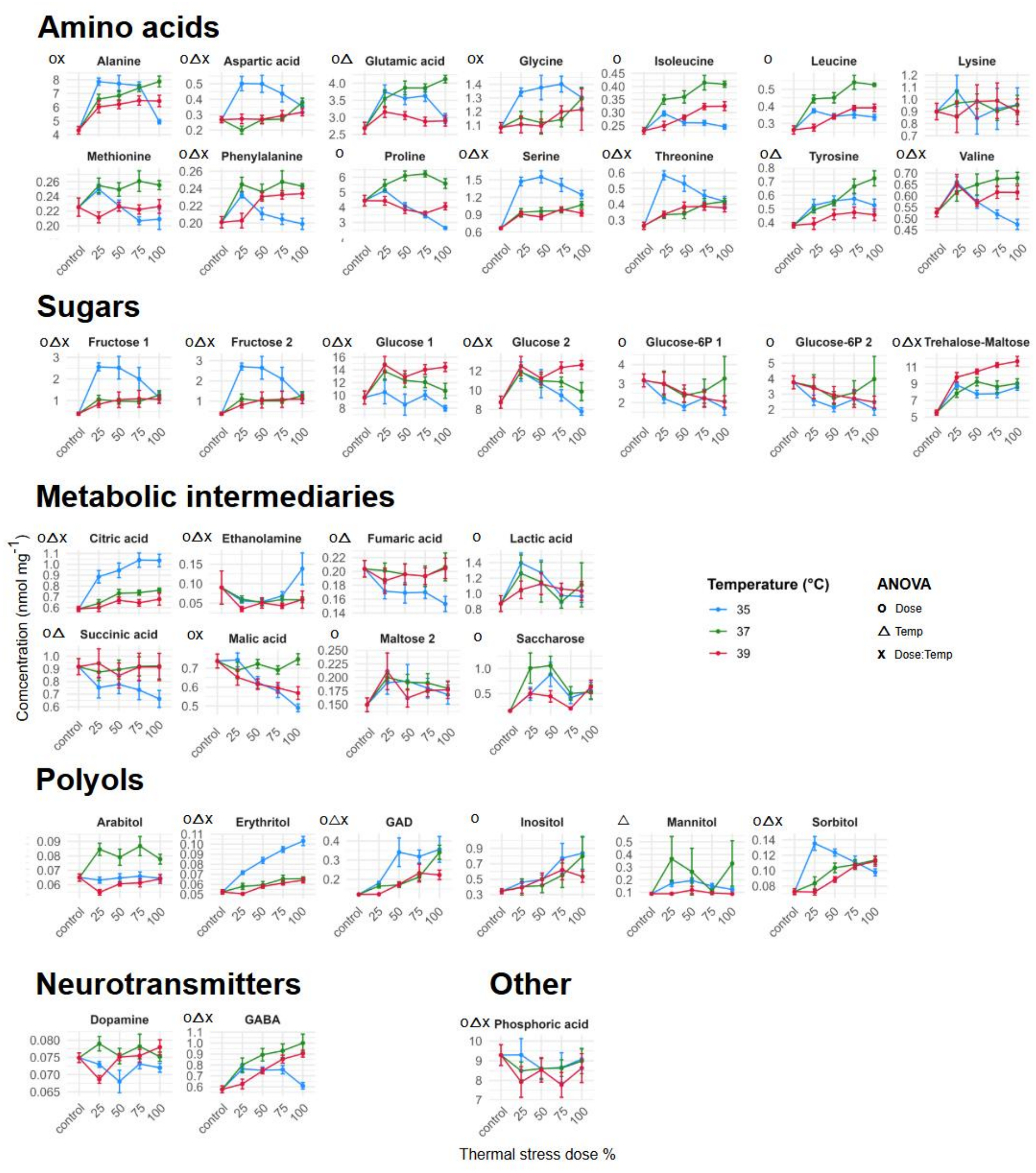
Dose-dependent response for each metabolite (concentration in nmol mg^−1^) across all temperature treatments. The two controls groups have been merged. Each point represents the mean of the 7 replicates, while error-bars represent standard error of means. Long names are abbreviated as follows: GABA (Gamma aminobutyric acid), GAD (gluconic acid, delta-lactone). For each metabolite, significant results of dose (circles), temperature (Temp; triangles) and/or the dose:temperature interaction (X) is given (two-way ANOVA, p ≤ 0.05; Supplemental 3).

For each metabolite, we investigated how the concentration varied across dose, temperature and for which there were a significant dose x temperatures interaction (Supplemental 3). For 33 metabolites (87%), a significant effect of stress dose was observed, primarily among amino acids and sugars. 22 metabolites (58%) revealed an effect between the different temperature treatments, while 20 metabolites (53%) had a significant interaction between the two measures (Figure 2).

### Time- and dose-dependent progression of the metabolome

A principal component analysis (PCA) was performed for all samples. Utilizing the first two principal components (PC) it was possible to describe a cumulated 43% of the variance in between all samples (Figure 3). No additional major source of variance was observed in the remaining PCs.

**Figure 3.**
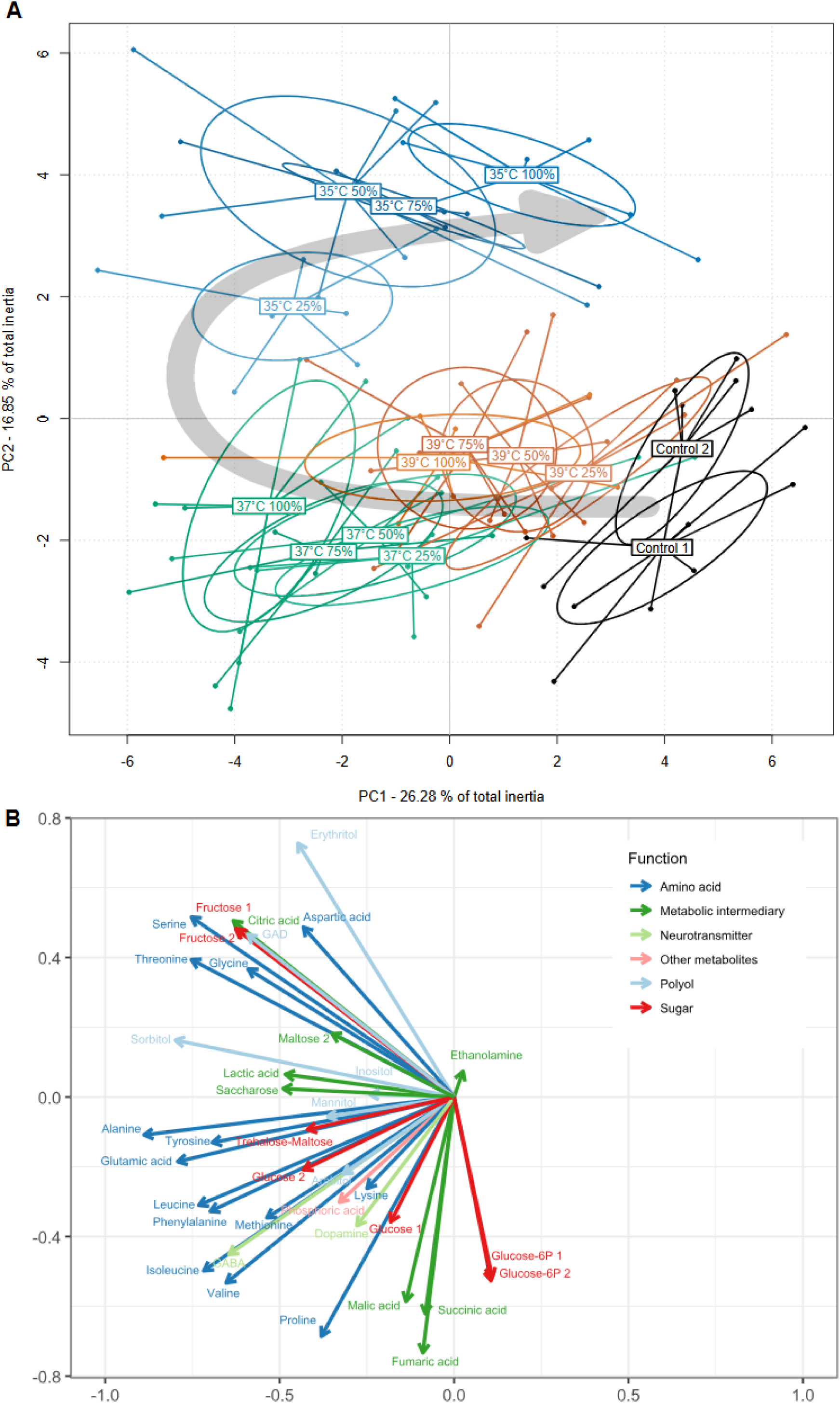
A)Principal component analysis (PCA) based on metabolomic profiles of whole-body extracts for each temperature-dose treatment. Boxes represent the centroid for each group, with points representing the respective samples within treatment-groups and ellipses represent one standard deviation from the centroid. Each treatment temperature is shown in a different color. Blue indicates 35°C, green indicates 37°C and red indicates 39°C. The grey arrow in the background indicates an apparent trend in metabolomic profiles across all samples following increasing duration of the thermal treatments from shortest (25 % dose at 39°C) to longest (100 % at 35°C). B) Loadings-vectors for each metabolites along the PC1-PC2 axis space. All vectors begin in origo and their directionality and length describe their respective relatedness to samples located in similar relations to origo in Figure 3A.

The three temperature treatments appeared to orient themselves along PC1 in a dose-dependent manner, with the higher dose treatments located furthest from the controls for 37°C and 39°C treatments, while the opposite pattern was observed for 35°C. This suggested that loadings that correlate strongly with PC1 will be important to understand the metabolomic response to variable stress doses at the respective temperatures. Additionally, a trend can be observed which appears to follow the exposure duration of each treatment (see grey arrow in Figure 3). At 37 and 39°C, treatments are positioned along PC1 according to their respective exposure durations (Appendix 7), and the lowest dose treatment for 35°C is located very close to the highest dose samples for 37°C along PC1, two samples with similar exposure duration (67 and 57 min respectively). Differences in PC2 are dominated by the differences between 35°C and the two other treatments, while a smaller difference between 37°C and 39°C can also be seen. Monte-Carlo randomization tests confirmed that all treatments were found to be significantly different when compared to their respective controls (p-value <0.01 across 10.000 permutations), both when considering the treatments together and individually.

### Increasing stress-dose causes varying functional changes in metabolome across temperature

Correlation analysis of loadings revealed that the variance between samples along PC1 was largely driven by differences in concentrations between the free amino acids, e.g. alanine, threonine and glutamic acid, located furthest from the controls, and metabolic intermediaries, e.g. ethanolamine and succinic acid, located closer to the control groups (Figure 4). This pattern echoes the observation that mostly amino acids and sugars were significantly affected by dose. The separation observed along PC2 mostly described the different nature of the 35°C treatment metabolome (Figure 2). Thus, the correlation analysis reveals that the metabolite characterizing the difference between the 35°C treatment and the other samples are primarily driven by a relative drop in concentration of e.g. fumaric acid, succinic acid and malic acid, and a simultaneous increase in others like citric acid.

**Figure 4.**
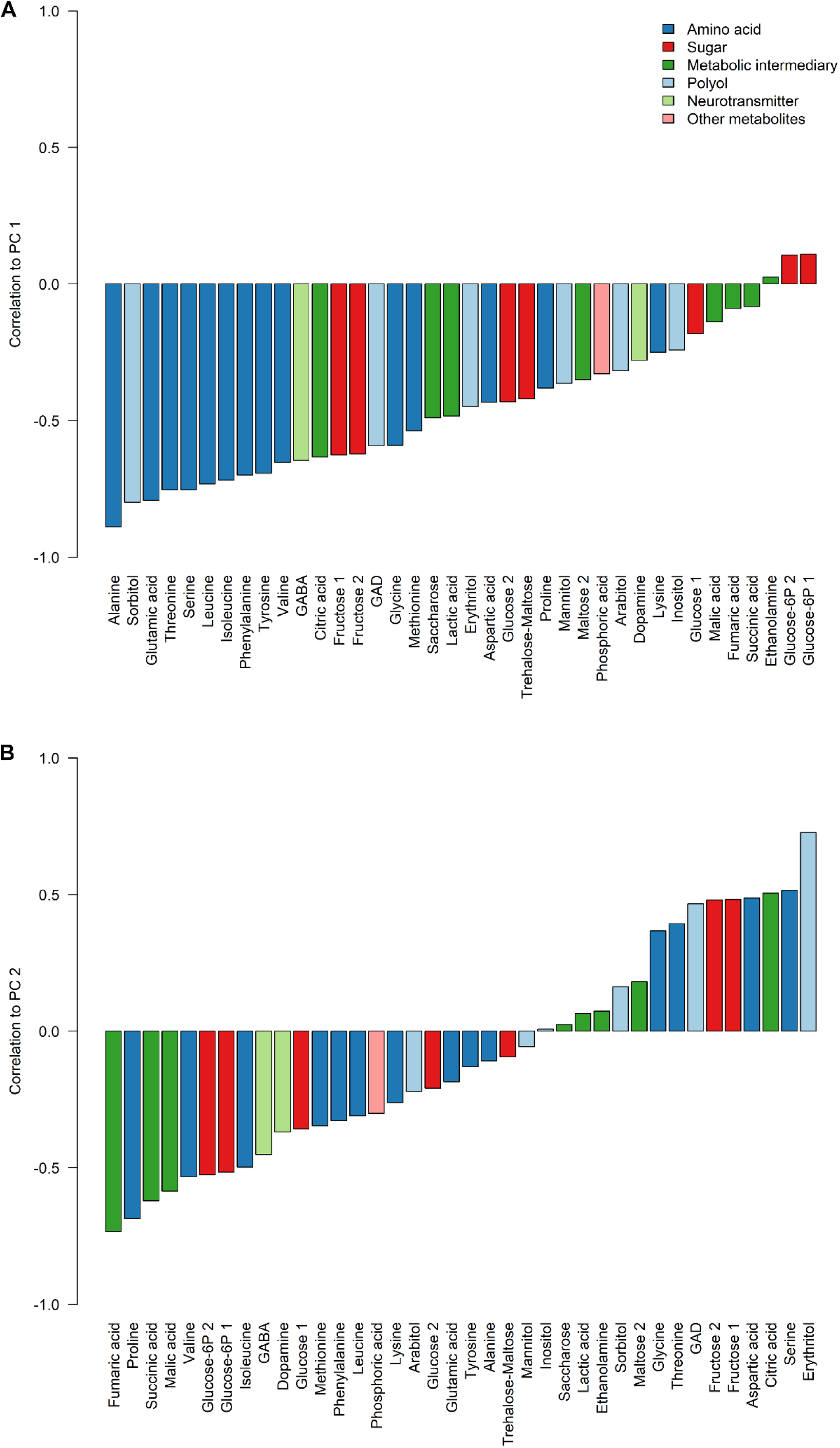
Correlation between the loading of each of the 38 metabolites and A) principal component 1 (PC1) and B) PC2, indicating the degree to which each metabolite is described by these two components. Colors represent functional group of the metabolite in question.

### Functional changes are conserved across high stressful temperatures, but opposite at moderate stressful temperatures

To visualize the correlation of loadings between different treatments as well as to determine which functional groups appear to drive the metabolomic differences, pairwise comparisons of the loadings are made. Separately within temperatures, each dose-treatment group was compared to their respective control group in three new PCA models. Within these, each loading of Metabolites across PC1 was ranked and compared pairwise to the other temperature treatments (Figure 5).

**Figure 5.**
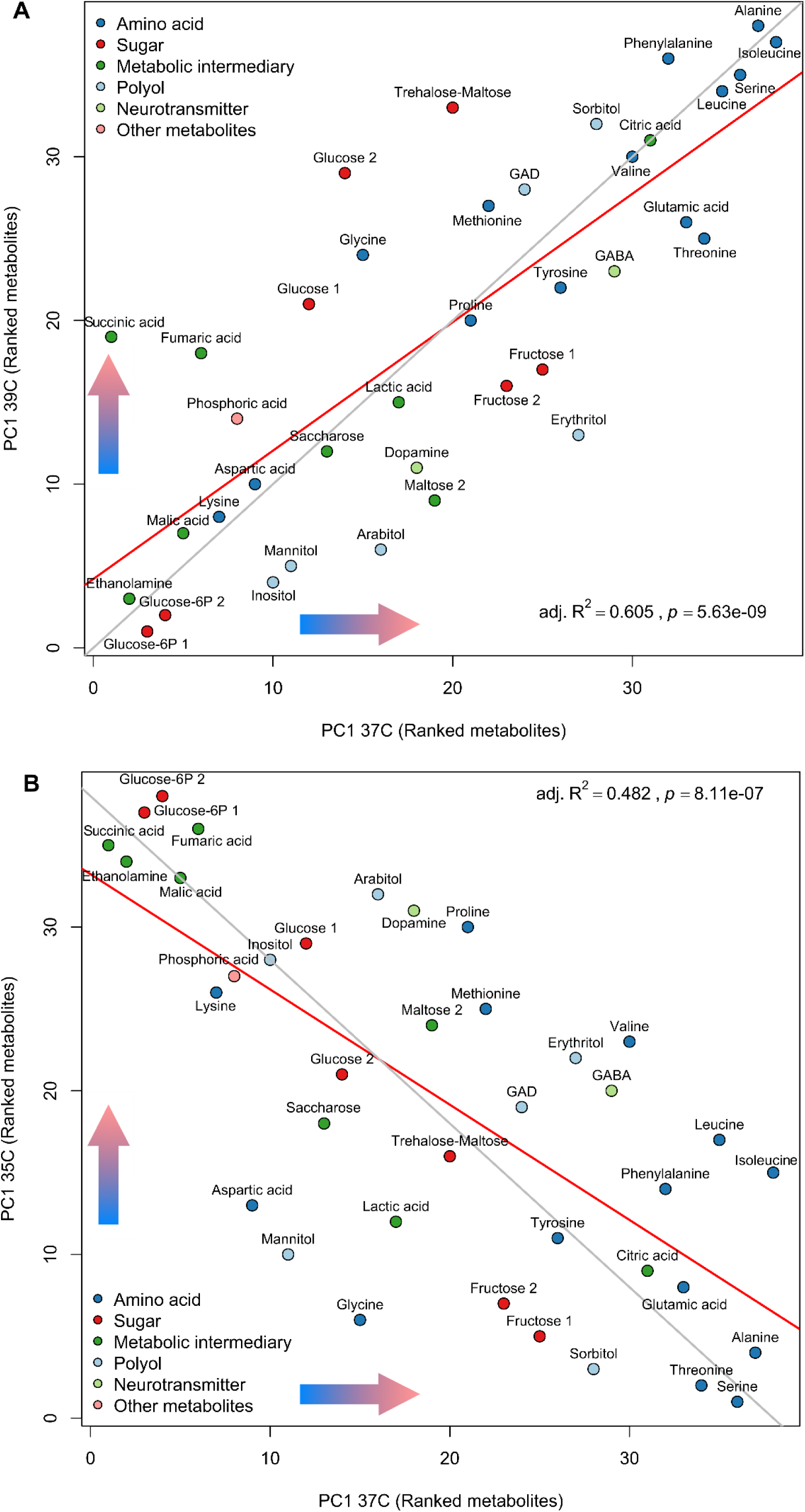
Pairwise comparisons of ranked loadings along PC1 for A) 37°C and 39°C treatments and B) 37°C and 35°C treatments. Ranks are from separate PCAs within each temperature treatment. Dot colors indicate the primary function group of each metabolite. The red line is the linear regressions (adjusted R^2^ and p-values are shown in the corner of each panel). The grey line is a linear function with intercept = 0 and slope = 1 (A) or intercept = 1 and slope = –1 (B). Blue-red arrows represent directionality of increasing thermal stress dose as per their respective PCA models.

With a relatively confident linear fit (R^2^ > 0.48, *p* < 0.001, Figure 5A), it appears that it is, largely the same metabolites that are correlated with higher stress dose for both 37 and 39°C. Higher concentrations of free amino acids drive most of this variance observed between the controls and the increasing dose treatments for 37 and 39°C. Conversely, almost all metabolic intermediaries appear to be correlated with low dose of stress in both treatments. However, the opposite is observed when comparing the ranked loadings of PC1 for 35°C against those of 37°C, where the metabolites that correlated with high stress in 37°C is correlated with low stress in 35°C, similar to the trend observed in the dose-response of individual metabolites (Figure 2). The same negative correlation between ranked loadings was observed when comparing 35*°C* against 39°C (Appendix 5).

## Discussion

In this study we characterized the whole-body metabolomic response of *Drosophila suzukii* across a gradient of heat stress ‘doses’ corresponding to exposures from 0% to 100% of the median survival time of the population (Lt_50_) at three stressful temperatures: 35, 37, and 39°C. By anchoring treatment durations to the Thermal Death Time (TDT) framework, we ensured that metabolomic differences across temperatures could be interpreted within a standardized physiological context, namely equivalent doses of stress at different temperatures. Based on the log-linear nature of the TDT phenotypes we expected the metabolomic profile to develop sequentially with increasing stress doses. Additionally, as previous work has reported the additive nature of stress doses at different temperatures (Ørsted et al., 2022), we hypothesized that the biochemical mechanisms driving the progress from healthy to stressed animals to be similar across the stressful range of temperatures, differing only in rate at higher temperatures.

### Validation of TDT-anchored treatments and dose-response physiology

At all temperature treatments, coma onset preceded the lethal durations in congruence with the general observation that sublethal thresholds are crossed before the accumulation of lethal damage, particularly at moderate to highly stressful temperatures as observed in other studies of lethal and sublethal responses (Ørsted et al., 2024). Both mortality (Lt_50_) and coma (Et_50_) durations followed the log-linear TDT relationship with very high coefficients of determination (R^2^ > 0.99 and R^2^ > 0.96, respectively). Similarly, heat coma progress with a higher thermal sensitivity coefficient (z = −1/slope) of 2.18 than for heat mortality (z = 3.16, Table S1) closely matching the similar values of 2.33 and 3.28, respectively, reported by Ørsted et al., 2024, confirming the reproducibility of these traits.

### Highly stressful temperatures alter protein expression

This study demonstrates that heat injury is associated with a reorganization of the metabolome, characterized by the accumulation of free amino acids and the depletion of metabolites involved in mitochondrial metabolism. These patterns demonstrate that thermal injury, as represented by the TDT model, captures a progression of physiological deterioration characterized by the increasing disruption of proteostasis and mitochondrial function. However, the extent and trajectory of these changes differed across temperatures and injury levels, such that equivalent injury levels do not necessarily correspond to identical metabolomic states. This pattern was most clearly expressed at 37°C and 39°C, where increasing stress dose was associated with progressive and dose-dependent accumulation of amino acids including alanine, isoleucine, and serine, alongside relative depletion of metabolic intermediaries such as succinic acid, fumaric acid, and malic acid in addition to key metabolites in glycolysis e.g. glucose-6P.

Two non-mutually exclusive mechanisms may explain the build-up of free amino acids following heat stress. Firstly, the increase in free amino acid concentrations under thermal stress has similarly been shown in aphids by Li et al., 2025 who argued that it was likely indicative of an increase in heat shock protein (HSP) production. This was based on both an increase in *Hsp70* expression (Li et al., 2023), and the fact that normal protein synthesis is considerably downregulated in favor of HSP’s during heat stress events, resulting in a potential build-up of free amino acids (Panniers, 1994). An alternative, though not mutually exclusive, explanation is that amino acid accumulation reflects increased protein degradation resulting from protein denaturation caused by severe thermal stress (Banfi et al., 2025; Malmendal et al., 2006). The observed increase in free amino acids therefore likely reflects the combined effects of elevated protein damage and increased investment in cellular repair and maintenance given that the production of HSP’s is largely because of their roles in protein stabilization during heat stress events (Banfi et al., 2025).

### Heat induced stress results in mitochondrial disruption and anaerobic metabolism

The depletion of metabolic intermediates, specifically members of the citric acid (TCA) cycle, such as malic acid, fumaric acid and succinic acid, seems to be most pronounced in the 35°C treatment. These metabolites are most meaningfully described by PC2 (Figure 3 and 4). Notably, an increase in citric acid is observed to behave exactly opposite these metabolites, with an elevated concentration in high stress samples. With citric acid being the initial constituent of this process, these results suggest an impairment of the TCA cycle, resulting in a depletion of subsequent intermediaries and an accumulation of citric acid. This would disrupt mitochondrial function and shift metabolism from aerobic to anaerobic pathways. This could also explain the depletion of glucose-6P, despite an impaired TCA cycle as it is continuously being used to create pyruvate, necessary for both the TCA cycle and anaerobic metabolism. The transition from aerobic to anaerobic metabolism due to heat stress has been reported in *Bombus eximius* where an increase in pyruvate kinase, but no increase in genes involved in the TCA cycle suggested a switch to anaerobic metabolism at high stressful temperatures (Kuo et al., 2023). Interestingly, these studies found an accumulation of intermediary metabolites as a consequence of heat stress rather than depletion. This difference is likely caused by the relatively lower stressful temperature only resulting in complete mortality after 7 days, as opposed to the relatively severe heat treatments used in our study. This could have resulted in a more complete cessation of mitochondrial activity and/or a more complete switch to anaerobic metabolism. Similarly, in heat-stressed aphids (Li et al., 2025), elevated TCA cycle intermediates coupled with increased lactic acid and alanine accumulation indicated impaired electron transport capacity and a compensatory shift toward anaerobic metabolism.

Importantly, these metabolomic changes were broadly conserved across temperatures. In all three temperature treatments, heat stress was generally associated with amino acid accumulation and the depletion of metabolites linked to energy metabolism, suggesting that similar physiological processes occur across different stressful temperatures. However, the magnitude of these responses differed across the temperature treatments. Amino acid accumulation was most pronounced at 37°C and 39°C, whereas the depletion of TCA cycle intermediates was higher in the 35°C treatment. Thus, while the qualitative nature of the stress response was largely conserved across temperatures, the metabolic trajectories leading to injury were not identical. These results suggest that heat injury may manifest through broadly similar physiological mechanisms across different stressful temperatures, but that the relative contribution and temporal progression of these mechanisms vary with stress temperature.

### Dose-dependent metabolomic profiles reveal time dependent response

The hypothesis that the biochemical mechanisms driving physiological stress accumulation in heat-stressed ectotherms are the same across different temperatures, but at increasing rates at higher temperatures does not appear to be supported by the metabolic evidence presented here. While we report similar metabolic profiles for the 37 and 39°C treatments (Figures 3 and 5A), there still appears to be a separation of the two along the PC1 axis. Specifically, for the same stress dose percentage, the 37°C treatment samples are consistently further along the axis and thus represent a more extreme metabolic changes relative to controls. In fact, the highest dose treatment at 39°C is nearest the two lowest dose treatments in 37°C, especially along the PC1 axis. This separation between the two treatments seems associated with exposure duration given that the 100% dose treatment at 39°C was exposed for 16 min compared to 14 min for the 25% treatment at 37°C. This suggests that the severity of the metabolic changes in heat stressed ectotherms depend largely on exposure duration, rather than thermal dose severity at individual temperatures as expected. This is further supported by a PCA analysis excluding 35°C in which this trend was also clear, with no shared metabolomic profile between identical doses at different temperatures, highlighting it as a robust signal that is not driven by the potential dominance of 35°C in the combined PCA analysis (Appendix 6). In fact, this analysis resulted in an almost perfectly linear relationship between the position on PC1 and the exposure duration of each treatment for the acutely stressful temperatures (Appendix 7).

In contrast, the substantially different metabolomic profiles at 35°C compared to 37 and 39°C suggest that temperature modulates the relative balance between metabolic processes rather than fundamentally altering the duration-dependent process. Specifically, at 35°C, TCA cycle disruption is more pronounced relative to amino acid accumulation, whereas the opposite pattern dominates at 37°C and 39°C. Thus, while exposure duration seem to remain the primary determinant of metabolomic progression, temperature might influence how metabolites are prioritized during the stress response.

When looking at the entire evolution of metabolomic profiles across all treatments, a pattern emerges in which acute stress at highly stressful temperatures causes an almost immediate increase in free amino acids, in particular alanine, and a depletion of TCA cycle intermediaries. This likely represents a rapid activation of adaptive responses in the form of increased HSP synthesis occurring in parallel with mitochondrial dysfunction and a metabolic shift from aerobic to anaerobic pathways. These effects are exacerbated until about 1 hour of treatment at which the path of the metabolomic profile shifts. After this point, the increased concentration of most free amino acids drops gradually while the depletion of TCA cycle intermediaries and anaerobic metabolism markers continue to increase, potentially representing a cascading failure of the mitochondrial system and a loss of proteostatic capacity. This suggests a 2-phase response, split into acute and chronic effects, where the considerably different metabolomic profiles of the 35°C samples could represent late-stage failure only possible given the expanded temporal window, while the higher temperatures present sufficient early lethality to remain only in the acute phase.

We recognize that this is only one potential explanation of the trends observed in the data presented, but considering the convincing time dependent relationship of the samples and the consistent metabolomic progression, we believe it to be a likely explanation. The fact that metabolomic profiles appear to be time dependent rather than temperature dependent is a novel finding and the presented results solidify the power of utilizing exposure times anchored in the TDT framework as it allows you to make physiologically relevant comparisons between different thermal dose treatments.

### Implications and future considerations for the TDT framework

While these results do not dispute the proven reliability of the predictive power of the TDT framework, it does raise an interesting point about the mechanistic background of the processes responsible for thermal damage accumulation at different stressful temperatures. This is especially relevant as a cautionary warning against extrapolating from the TDT relationship either toward even higher stressful temperatures or towards permissive temperatures. We suggest a conservative approach, as it appears that the system is more complex than previously assumed. This would be especially true when nearing T_c_ where significantly longer exposure durations allow for active repair or heat-hardening mechanisms, which will further complicate the thermal response, especially the metabolic profile. This also raises an important question in regard to the additivity of the stress dose at different temperatures. While the additive nature of exposing in fractional doses, e.g. 50 %, of Lt_50_ at different temperatures can be reliably predicted by the TDT model (Byrge et al., 2026; Ørsted et al., 2022), our present results question the assumption that similar mechanisms result in heat failure at different temperatures. At least it appears that the same ‘thermal dose’ at different temperatures is not necessarily driven by the same metabolic disruptions. In fact, an interesting extension would be to investigate additivity of the metabolic response, i.e. whether the metabolome of individuals treated with the same stress dose, but at different combinations of temperatures can be predicted from individual treatments. This would help to further elucidate the complex relationship between exposure time and temperature. Ultimately, our ability to understand and predict ectotherm responses and vulnerability to climate warming hinges on broadening our mechanistic understanding of thermal performance and limits and validating these dynamics across different taxa and traits under natural conditions.

## Appendices

## Appendix 1

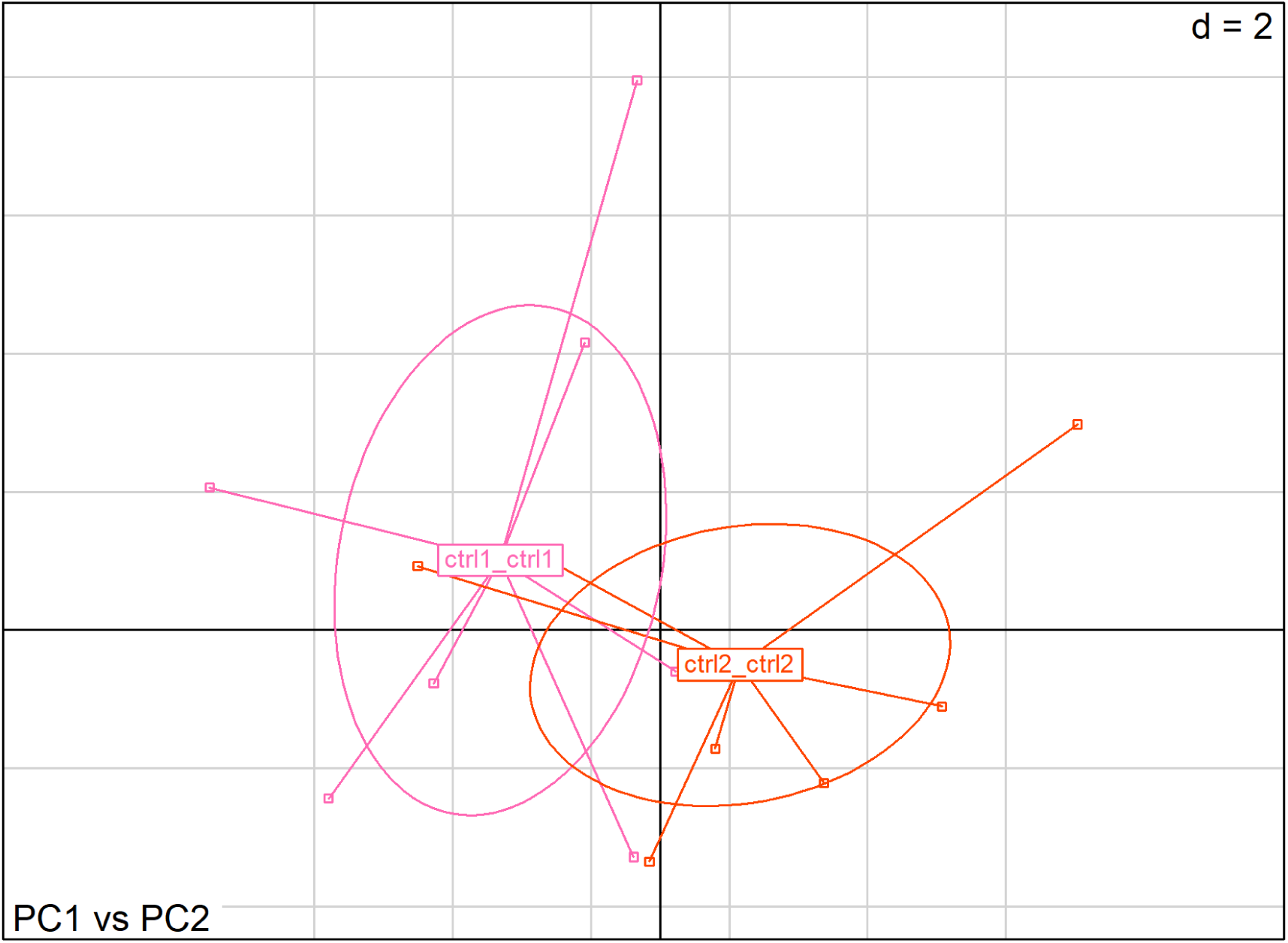

*Principal component analysis (PCA) based on metabolomic profiles of whole-body extracts for each of the two control treatments. Boxes represent the centroid for each group, with points representing the respective samples within control-groups and ellipses represent one standard deviation from the centroid. Each control-group is shown in a different color. Pink indicates Control1, Red indicates Control2*.

## Appendix 2

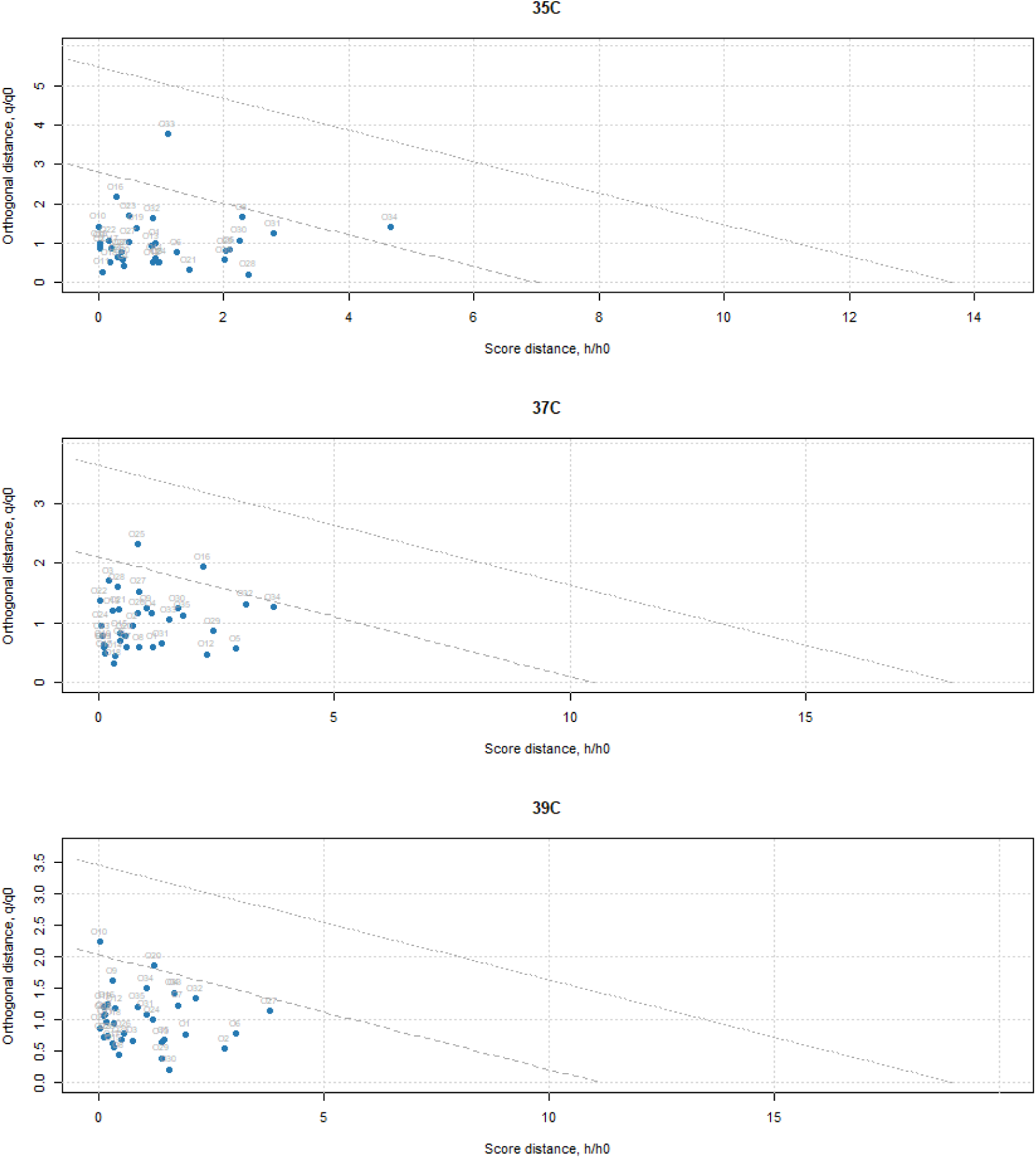

Distance plots for samples at 35, 37, and 39 °C, showing normalized score distances (h/h₀) and orthogonal distances (q/q₀). Each point represents an individual sample. Score distances describe the variation within the model space, whereas orthogonal distances represent deviations from the model. The dashed and dotted lines indicate thresholds for extreme values and outliers respectively.

## Appendix 3

*Model statistics for the Log-linear regressions of Et_50_ (for coma) and Lt_50_ values (Thermal Death Time (TDT) for mortality) obtained from dose-response models (Figure 1)*.

| **Model** | **Slope** | **z** | **R<sup>2</sup>** | **Intercept** |
|---|---|---|---|---|
| Survival | -0.316 | 3.163 | 0.999 | 13.476 |
| Coma | -0.458 | 2.183 | 0.966 | 18.237 |
| Survival (Ørsted et. al. 2024) | -0.305 | 3.277 | 0.977 | 13.122 |
| Coma (Ørsted et. al. 2024) | -0.429 | 2.330 | 0.986 | 17.362 |

## Appendix 4

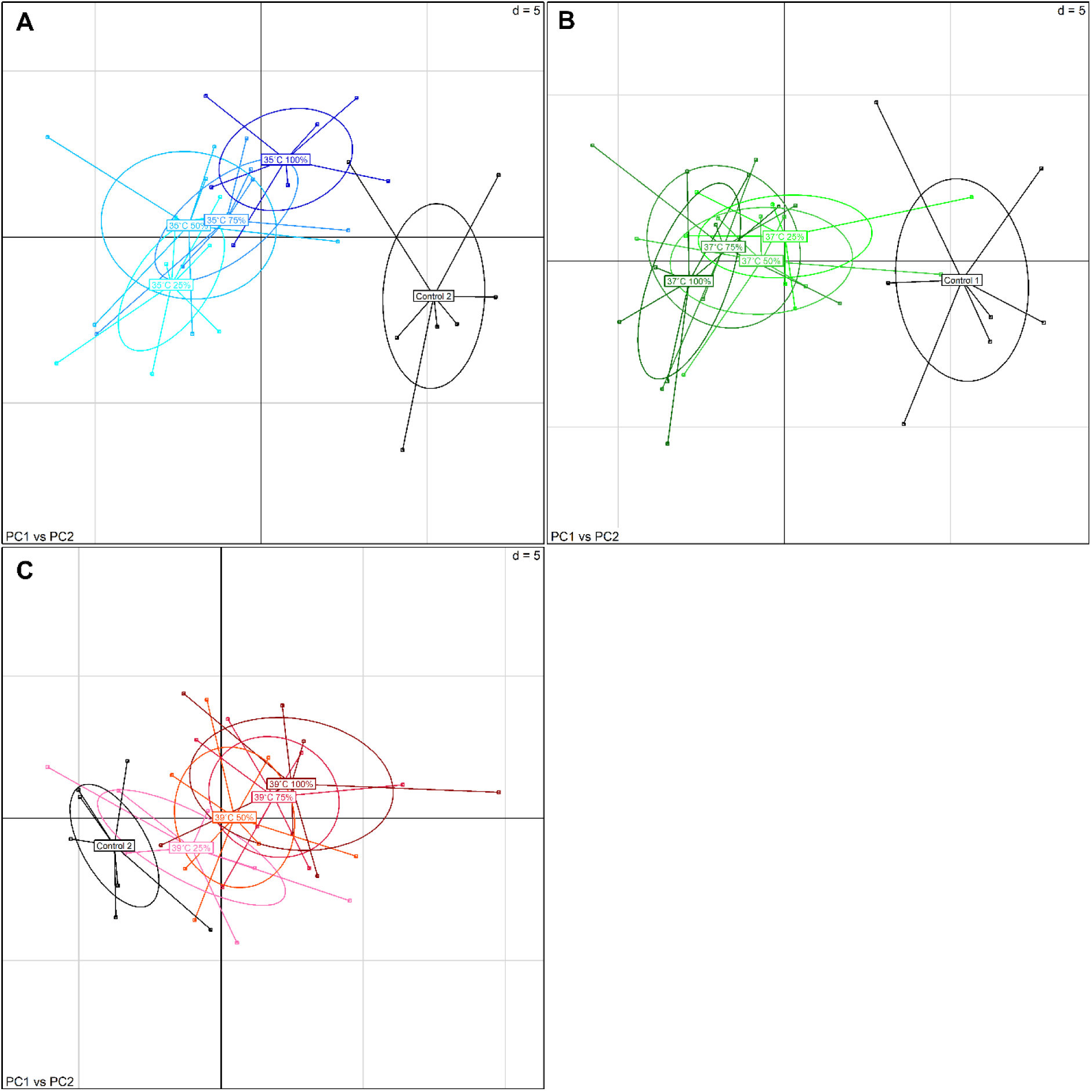

*Principal component analysis (PCA) based on metabolomic profiles of whole-body extracts for each temperature-dose treatment, namely A) 35°C, B) 37°C and C) 39°C. Boxes represent the centroid for each group, with points representing the respective samples within treatment-groups and ellipses represent one standard deviation from the centroid. Each treatment temperature is shown in a different color-gradient*

## Appendix 5

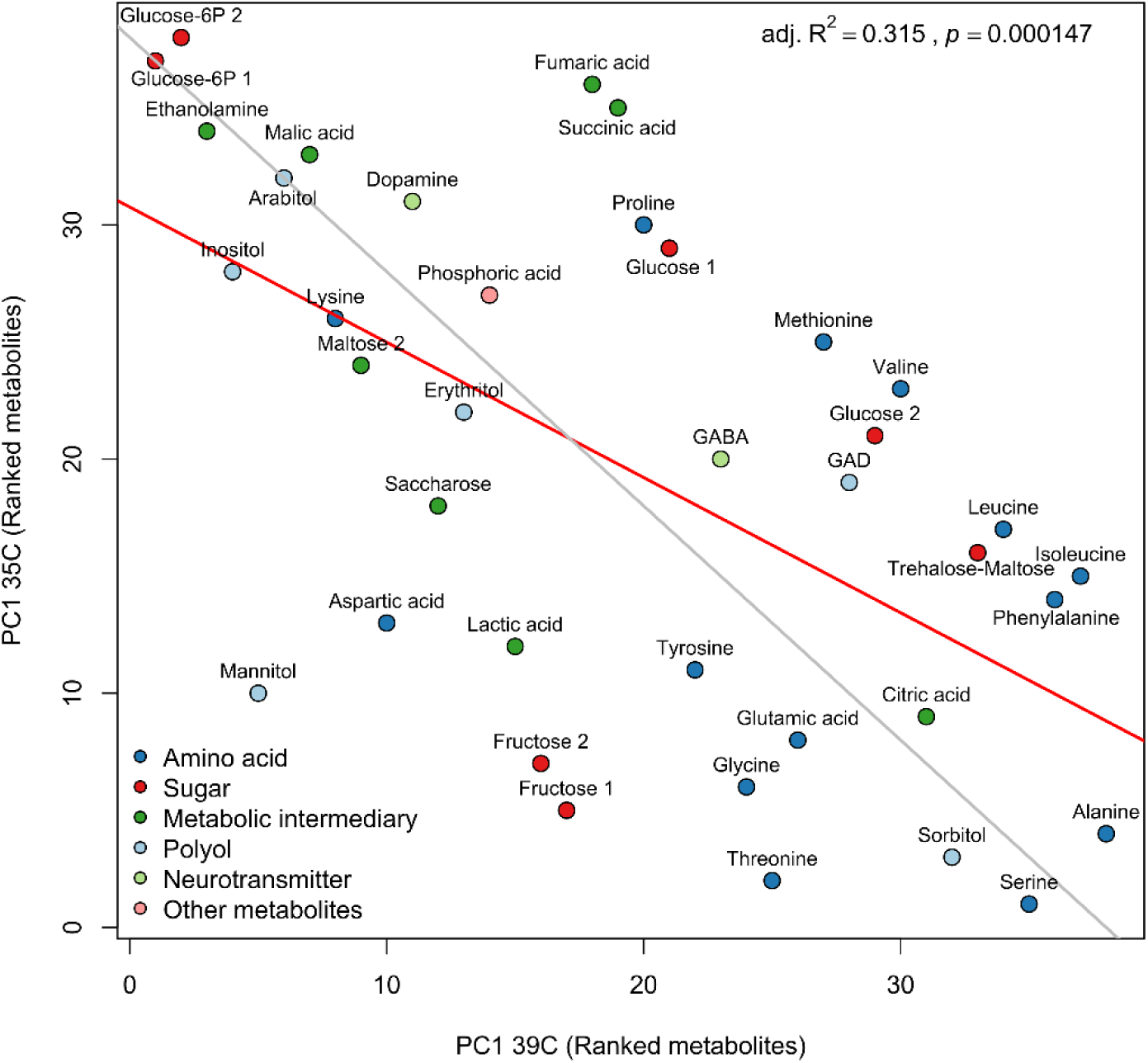

*Pairwise comparisons of ranked loadings along PC1 for 35°C and 39°C treatments. Ranks are from separate PCAs within each temperature treatment. Dot colors indicate the primary function group of each metabolite. The red line is a linear regression (adjusted R^2^ and p-values are shown in the corner of each panel). The grey line is a linear function with intercept = 0 and = –1*.

## Appendix 6

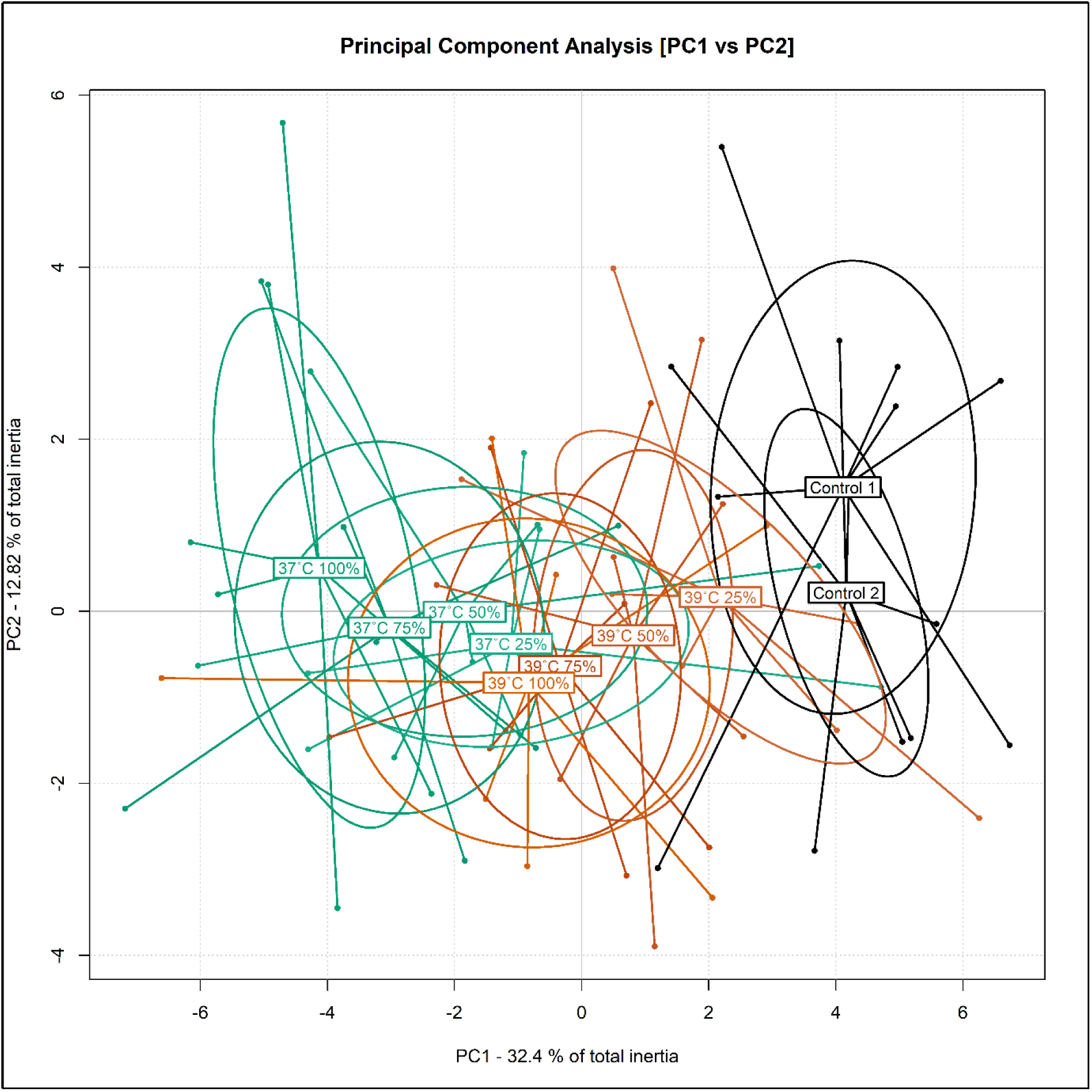

*Principal component analysis (PCA) based on metabolomic profiles of whole-body extracts for the two acute temperature treatments. Boxes represent the centroid for each group, with points representing the respective samples within treatment-groups and ellipses represent one standard deviation from the centroid. Each treatment temperature is shown in a different color. Green indicates 37°C and red indicates 39*°*C*.

## Appendix 7

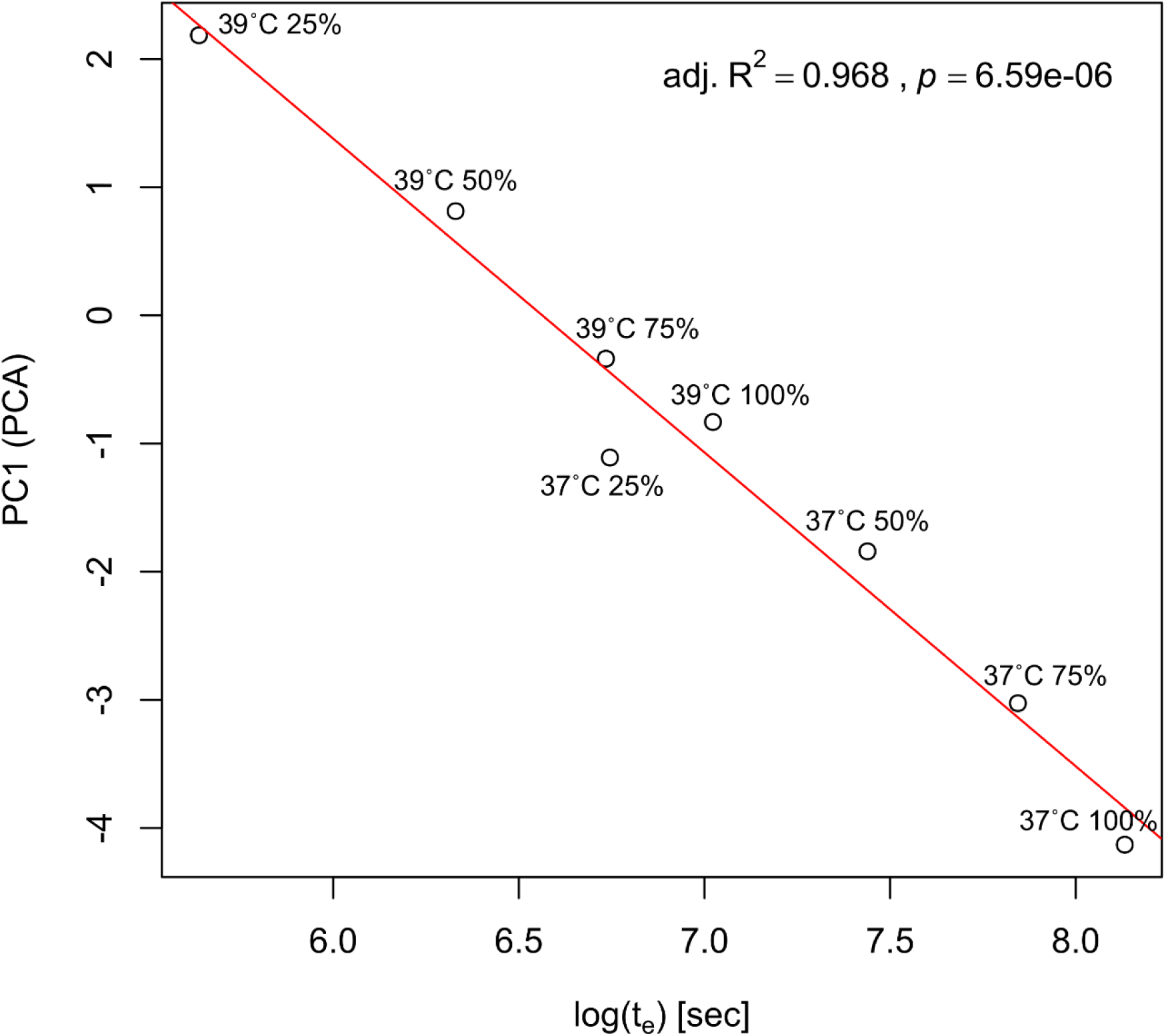

*Pairwise comparisons between the logarithm of the exposure duration (sec) and the PC1 coordinate of the centroid for each treatment group as per the PCA analysis in Figure 3. The red line is the linear regression (adjusted R^2^ and p-value are shown in the corner)*.

## Acknowledgements

We are grateful to EcoChimie Platform (EcoChim) from UAR 3343 OSERen (University of Rennes) for access to metabolomics facilities and support.

## Author contributions

**Jonas Bruhn Wesseltoft:** conceptualization, data curation, formal analysis, investigation, methodology, visualization, writing – original draft, writing – review and editing.

**Herve Colinet:** conceptualization, formal analysis, investigation, methodology, visualization, writing – review and editing.

**Nathalie Le Bris:** data curation, formal analysis, investigation, methodology, software, writing – review and editing.

**Andreas Havbro Faber:** writing – original draft, writing – review and editing.

**Johannes Overgaard:** conceptualization funding acquisition, investigation, methodology, supervision, writing – review and editing.

**Michael Ørsted:** conceptualization, formal analysis, funding acquisition, investigation, methodology, project administration, resources, supervision, visualization, writing – original draft, writing – review and editing.

## Data availability

Metabolomics data and TDT data can be found in the supplemental materials (Supplemental 2 & 1). The metabolomic spectra files will be provided upon request.

## Bibliography

Arnold, P. A., Noble, D. W. A., Nicotra, A. B., Kearney, M. R., Rezende, E. L., Andrew, S. C., Briceño, V. F., Buckley, L. B., Christian, K. A., Clusella-Trullas, S., Geange, S. R., Guja, L. K., Jiménez Robles, O., Kefford, B. J., Kellermann, V., Leigh, A., Marchin, R. M., Mokany, K., & Bennett, J. M. (2025). A Framework for Modelling Thermal Load Sensitivity Across Life. Global Change Biology, 31(7). 10.1111/gcb.70315

Banfi, D., Bianchi, T., Mastore, M., & Brivio, M. F. (2025). The Role of Heat Shock Proteins in Insect Stress Response, Immunity, and Climate Adaptation. Insects, 16(7), 741. 10.3390/insects16070741

Bowler, K., & Kashmeery, A. M. S. (1979). Recovery from heat injury in the blowfly, Calliphora erythrocephala. Journal of Thermal Biology, 4(3), 197–202. 10.1016/0306-4565(79)90001-9

Bundy, J. G., Davey, M. P., & Viant, M. R. (2009). Environmental metabolomics: a critical review and future perspectives. Metabolomics, 5(1), 3–21. 10.1007/s11306-008-0152-0

Byrge, C. G., Le Duff, L., Colinet, H., Andersen, M. K., & Overgaard, J. (2026). Using thermal death time models to analyze cold stress resistance across Drosophila species. Functional Ecology, 40(8), 2363–2378. 10.1111/1365-2435.70379

Colinet, H., Larvor, V., Laparie, M., & Renault, D. (2012). Exploring the plastic response to cold acclimation through metabolomics. Functional Ecology, 26(3), 711–722. 10.1111/j.1365-2435.2012.01985.x

Colinet, H., Lehnhoff, C., & Raynaud-Berton, B. (2025). The Critical Impact of Sub- and Supraoptimal Temperatures on Male Fertility Potential of an Invasive Fruit Fly. Ecology and Evolution, 15(6). 10.1002/ece3.71515

Colinet, H., Sinclair, B. J., Vernon, P., & Renault, D. (2015). Insects in Fluctuating Thermal Environments. Annual Review of Entomology, 60(1), 123–140. 10.1146/annurev-ento-010814-021017

Faber, A., Møller, F., Ørsted, M., Ehlers, B., & Overgaard, J. (2026). Separating good from bad – a methodological assessment of the critical temperature that separates stressful and permissive temperatures in ectotherms. 10.32942/X2SM1B

Faber, A., Ørsted, M., & Ehlers, B. K. (2024). Application of the thermal death time model in predicting thermal damage accumulation in plants. Journal of Experimental Botany, 75(11), 3467–3482. 10.1093/jxb/erae096

Feder, M. E., & Hofmann, G. E. (1999). HEAT-SHOCK PROTEINS, MOLECULAR CHAPERONES, AND THE STRESS RESPONSE: Evolutionary and Ecological Physiology. Annual Review of Physiology, 61(1), 243–282. 10.1146/annurev.physiol.61.1.243

Fry, F. E. J., Hart, J. S., & Walker, K. F. (1946). Lethal Temperature Relations for a Sample of Young Speckled Trout, Salvelinus fontinalis. Publications of the Ontario Fisheries Research Laboratory, 54, 9–35.

Hasanuzzaman, M., Nahar, K., Alam, Md., Roychowdhury, R., & Fujita, M. (2013). Physiological, Biochemical, and Molecular Mechanisms of Heat Stress Tolerance in Plants. International Journal of Molecular Sciences, 14(5), 9643–9684. 10.3390/ijms14059643

Hayward, S. AL, & Colinet, H. (2023). Metabolomics as a tool to elucidate biochemical cold adaptation in insects. Current Opinion in Insect Science, 58, 101061. 10.1016/j.cois.2023.101061

Holzmann, K. L., Schmitzer, T., Abels, A., Čorkalo, M., Mitesser, O., Kortmann, M., Alonso-Alonso, P., Correa-Carmona, Y., Pinos, A., Yon, F., Alvarado, M., Forsyth, A., Lopera-Toro, A., Brehm, G., Keller, A., Otieno, M., Steffan-Dewenter, I., & Peters, M. K. (2026). Limited thermal tolerance in tropical insects and its genomic signature. Nature, 651(8106), 672–678. 10.1038/s41586-026-10155-w

Jørgensen, L. B., Malte, H., Ørsted, M., Klahn, N. A., & Overgaard, J. (2021). A unifying model to estimate thermal tolerance limits in ectotherms across static, dynamic and fluctuating exposures to thermal stress. Scientific Reports, 11(1), 12840. 10.1038/s41598-021-92004-6

Jørgensen, L. B., Malte, H., & Overgaard, J. (2019). How to assess Drosophila heat tolerance: Unifying static and dynamic tolerance assays to predict heat distribution limits. Functional Ecology, 33(4), 629–642. 10.1111/1365-2435.13279

Jørgensen, L. B., Ørsted, M., Malte, H., Wang, T., & Overgaard, J. (2022). Extreme escalation of heat failure rates in ectotherms with global warming. Nature, 611(7934), 93–98. 10.1038/s41586-022-05334-4

Jutfelt, F., Norin, T., Ern, R., Overgaard, J., Wang, T., McKenzie, D. J., Lefevre, S., Nilsson, G. E., Metcalfe, N. B., Hickey, A. J. R., Brijs, J., Speers-Roesch, B., Roche, D. G., Gamperl, A. K., Raby, G. D., Morgan, R., Esbaugh, A. J., Gräns, A., Axelsson, M., … Clark, T. D. (2018). Oxygen- and capacity-limited thermal tolerance: blurring ecology and physiology. Journal of Experimental Biology, 221(1). 10.1242/jeb.169615

Kellermann, V., Loeschcke, V., Hoffmann, A. A., Kristensen, T. N., Fløjgaard, C., David, J. R., Svenning, J.-C., & Overgaard, J. (2012). PHYLOGENETIC CONSTRAINTS IN KEY FUNCTIONAL TRAITS BEHIND SPECIES’ CLIMATE NICHES: PATTERNS OF DESICCATION AND COLD RESISTANCE ACROSS 95 DROSOPHILA SPECIES. Evolution, 66(11), 3377–3389. 10.1111/j.1558-5646.2012.01685.x

Kellermann, V., Overgaard, J., Hoffmann, A. A., Fløjgaard, C., Svenning, J.-C., & Loeschcke, V. (2012). Upper thermal limits of Drosophila are linked to species distributions and strongly constrained phylogenetically. Proceedings of the National Academy of Sciences, 109(40), 16228–16233. 10.1073/pnas.1207553109

Kuo, Y., Lu, Y.-H., Lin, Y.-H., Lin, Y.-C., & Wu, Y.-L. (2023). Elevated temperature affects energy metabolism and behavior of bumblebees. Insect Biochemistry and Molecular Biology, 155, 103932. 10.1016/j.ibmb.2023.103932

Li, Y.-J., Ma, C.-S., Le Bris, N., Colinet, H., & Renault, D. (2025). Metabolic responses provide insight into interspecific variation in heat tolerance of three co-existing pest aphid species. Journal of Experimental Biology, 228(6). 10.1242/jeb.249365

Li, Y.-J., Ma, C.-S., Yan, Y., Renault, D., & Colinet, H. (2023). The interspecific variations in molecular responses to various doses of heat and cold stress: The case of cereal aphids. Journal of Insect Physiology, 147, 104520. 10.1016/j.jinsphys.2023.104520

Malmendal, A., Overgaard, J., Bundy, J. G., Sørensen, J. G., Nielsen, N. Chr., Loeschcke, V., & Holmstrup, M. (2006). Metabolomic profiling of heat stress: hardening and recovery of homeostasis in Drosophila. American Journal of Physiology-Regulatory, Integrative and Comparative Physiology, 291(1), R205–R212. 10.1152/ajpregu.00867.2005

Mensch, J., Kreiman, L., Schilman, P. E., Hasson, E., Renault, D., & Colinet, H. (2021). Divergent metabolomic profiles of cold-exposed mature and immature females of tropical versus temperate Drosophila species. Comparative Biochemistry and Physiology Part A: Molecular & Integrative Physiology, 258, 110995. 10.1016/j.cbpa.2021.110995

Noer, N. K., Sørensen, M. H., Colinet, H., Renault, D., Bahrndorff, S., & Kristensen, T. N. (2022). Rapid Adjustments in Thermal Tolerance and the Metabolome to Daily Environmental Changes – A Field Study on the Arctic Seed Bug Nysius groenlandicus. Frontiers in Physiology, 13. 10.3389/fphys.2022.818485

Olsson, T., MacMillan, H. A., Nyberg, N., Stærk, D., Malmendal, A., & Overgaard, J. (2016). Hemolymph metabolites and osmolality are tightly linked to cold tolerance of Drosophila species: a comparative study. Journal of Experimental Biology. 10.1242/jeb.140152

Ørsted, M., Jørgensen, L. B., Hůla, P., & Overgaard, J. (2026). Integrating Physiological Rates of Thermal Stress and Repair Predicts Heat Failure During Temperature Fluctuations. Ecology Letters, 29(5). 10.1111/ele.70398

Ørsted, M., Jørgensen, L. B., & Overgaard, J. (2022). Finding the right thermal limit: a framework to reconcile ecological, physiological and methodological aspects of CTmax in ectotherms. Journal of Experimental Biology, 225(19). 10.1242/jeb.244514

Ørsted, M., Willot, Q., Olsen, A. K., Kongsgaard, V., & Overgaard, J. (2024). Thermal limits of survival and reproduction depend on stress duration: A case study of Drosophila suzukii. Ecology Letters, 27(3). 10.1111/ele.14421

Overgaard, J., Kearney, M. R., & Hoffmann, A. A. (2014). Sensitivity to thermal extremes in Australian Drosophila implies similar impacts of climate change on the distribution of widespread and tropical species. Global Change Biology, 20(6), 1738–1750. 10.1111/gcb.12521

Panniers, R. (1994). Translational control during heat shock. Biochimie, 76(8), 737–747. 10.1016/0300-9084(94)90078-7

Rezende, E. L., Castañeda, L. E., & Santos, M. (2014). Tolerance landscapes in thermal ecology. Functional Ecology, 28(4), 799–809. 10.1111/1365-2435.12268

Schow-Madsen, M., Lund, M., Them, M. D., & Overgaard, J. (2025). Crossing thermal boundaries: Quantifying the impact of sublethal heat stress on growth in black soldier fly (Hermetia illucens). Functional Ecology, 39(7), 1638–1651. 10.1111/1365-2435.70059

Sinclair, B. J., Marshall, K. E., Sewell, M. A., Levesque, D. L., Willett, C. S., Slotsbo, S., Dong, Y., Harley, C. D. G., Marshall, D. J., Helmuth, B. S., & Huey, R. B. (2016). Can we predict ectotherm responses to climate change using thermal performance curves and body temperatures? Ecology Letters, 19(11), 1372–1385. 10.1111/ele.12686

Sunday, J. M., Bates, A. E., & Dulvy, N. K. (2012). Thermal tolerance and the global redistribution of animals. Nature Climate Change, 2(9), 686–690. 10.1038/nclimate1539

van Heerwaarden, B., & Sgrò, C. M. (2021). Male fertility thermal limits predict vulnerability to climate warming. Nature Communications, 12(1), 2214. 10.1038/s41467-021-22546-w

Vornanen, M. (2020). Feeling the heat: source–sink mismatch as a mechanism underlying the failure of thermal tolerance. Journal of Experimental Biology, 223(16). 10.1242/jeb.225680

Wesseltoft, J. B., de Jonge, N., Hansen, M. M., Høye, T. T., Ørsted, M., & Kristensen, T. N. (2026). Heat but Not Cold Tolerance Is Phylogenetically Constrained in Greenlandic Terrestrial Arthropods Under Future Global Warming. Global Change Biology, 32(1). 10.1111/gcb.70687

Williams, C. M., Watanabe, M., Guarracino, M. R., Ferraro, M. B., Edison, A. S., Morgan, T. J., Boroujerdi, A. F. B., & Hahn, D. A. (2014). Cold adaptation shapes the robustness of metabolic networks in Drosophila melanogaster. Evolution, 68(12), 3505–3523. 10.1111/evo.12541

